# Position × action coding in the medial entorhinal cortex of flying bats

**DOI:** 10.64898/2026.12.13.773630

**Authors:** Gily Ginosar, Daniel McNamee, Liora Las, Nachum Ulanovsky

## Abstract

Spatially tuned cells in the medial entorhinal cortex (MEC) are typically studied while animals move randomly, but real-world navigation also involves directed navigational actions such as approaching or departing from specific locations. The impact of such actions on MEC spatial coding remains unknown. In bats, each flight begins and ends with two directed actions: takeoff and landing. Here we recorded from the MEC of flying bats, and found that about a quarter of the neurons, mostly in the deep layers, coded sparsely and selectively for specific combinations of actions and actionable-locations: They were active near a specific platform (out of 6–11 available platforms) during landing or takeoff, but not when the bat flew through the same space during random foraging, and not in mid-air where no such action was possible. We extended reinforcement-learning models of grid cells from random-movement to directed-movement, and showed that these position × action neurons may form a low-dimensional compositional basis for flexible, action-dependent spatial maps.

## Introduction

The medial entorhinal cortex (MEC) contains a wide range of spatially tuned neurons, including head direction cells, border cells, and grid cells ^1–7^. These neurons are typically characterized while animals forage randomly for food that is scattered by the experimenters uniformly, in order to ensure even sampling of the environment by the navigating animal. However, real-world navigation is not purely random, and animals also perform directed navigational actions: movements directed towards or away a specific location, such as approaching it or departing it. Here, by ‘action’ we refer to such navigational actions. It remains unknown whether the MEC encodes the same location differently when the animal passes through it at random or as part of a directed navigational action.

Bats offer a unique opportunity to address this question, because the natural exploratory behavior of bats includes different types of actions – most notably bats flexibly switch between flight behavior, including random flight, and two types of directed actions: takeoff (directed away from an object, e.g. a platform) and landing (directed toward a platform). In a confined space such as a cave, each flight of a bat begins with a takeoff, turns into random flight, and ends with a landing. While extensive work has characterized neural coding during random flight in cave-like flight rooms ^7–9^, and in long tunnels ^10^, little is known about the neural coding of the other types of navigation-related actions – such as takeoff and landing.

We analyzed previously recorded MEC data from bats flying freely in a large room containing 6–11 rest platforms ^7^, a setup that encouraged the naturalistic alternation between random and directed flight. The platforms were the only places where the bats could stop and rest, and therefore the only locations where landing and takeoff were possible. They thus formed actionable locations: locations that allow a specific action, similar to what Gibson termed affordances, the actions that the environment offers to the animal ^11^. This allowed us to compare neural activity at the same spatial locations – near the platforms – as they were used under different navigational actions: landing, takeoff, or random-foraging flight that does not engage with the platform (pass-by).

We found that about a quarter of the recorded MEC neurons fired near a specific platform, but only during a specific directed action – landing or takeoff – and not when the bat flew past the same platform in non-directed flight. Thus, the MEC encoded these actionable locations differently, depending on whether the bat was performing that action there, or passing through it in random flight. To our knowledge, this is the first report of tuning to position × action in the MEC. Most of the ‘position × action cells’ coded for a single combination of platform and action, with different cells preferring different combinations. Notably, these cells were found predominantly in the deep layers of MEC, which receive hippocampal outputs and project them to the neocortex ^12,13^.

Finally, building on reinforcement-learning (RL) theories of MEC grid cells ^14–16^, we demonstrated what could be the role of position × action cells. In these theories, grid cells are described as the low-dimensional decomposition of the hippocampal spatial map. However, grid cells in these theories emerge only under random movement ^14–16^ – whereas natural navigation constantly alternates between random and directed movement. It has therefore remained unclear, within the RL framework, which spatial representation would support the natural, flexible switching between random and directed movement. Here, we generalized this RL framework by applying the same decomposition to a non-homogeneous transition matrix, which included directed movement toward and away from the platforms, rather than to solely a random walk. This yielded, alongside grid cells, components resembling our experimentally-recorded position × action cells. This suggests that the MEC may represent space with a flexible, compositional code: a stable grid scaffold combined with position × action signals recruited during specific directed actions.

## Results

### Action-specific spatial coding in entorhinal neurons

To record cells in the MEC, we trained Egyptian fruit bats to fly in a large room (5.8 × 4.6 × 2.7 m), while we wirelessly recorded the activity of single neurons in MEC and tracked the bat’s position with two cameras (Methods). Bats could land, rest, and take-off from 6–11 rest platforms placed near the walls (Figure 1A) ^7^. The platforms were the only locations where bats could land, rest, or obtain food – making them salient, actionable locations. All the platforms had the same shape and color (black 12-cm diameter balls; one bat had one different platform, see Methods), and all were repeatedly rebaited throughout the session, so that food availability was similar across platforms. Bats alternated between two flight modes: (i) random flight through the room, and (ii) directed actions of takeoff from a platform or landing on a platform. Flight direction was highly-variable in the center of the room, consistent with random flight there (Figure S1). We recorded from 3 bats 170 cells that met criteria of minimal session-duration and minimal number of spikes in-air (Methods).

**Figure 1.**
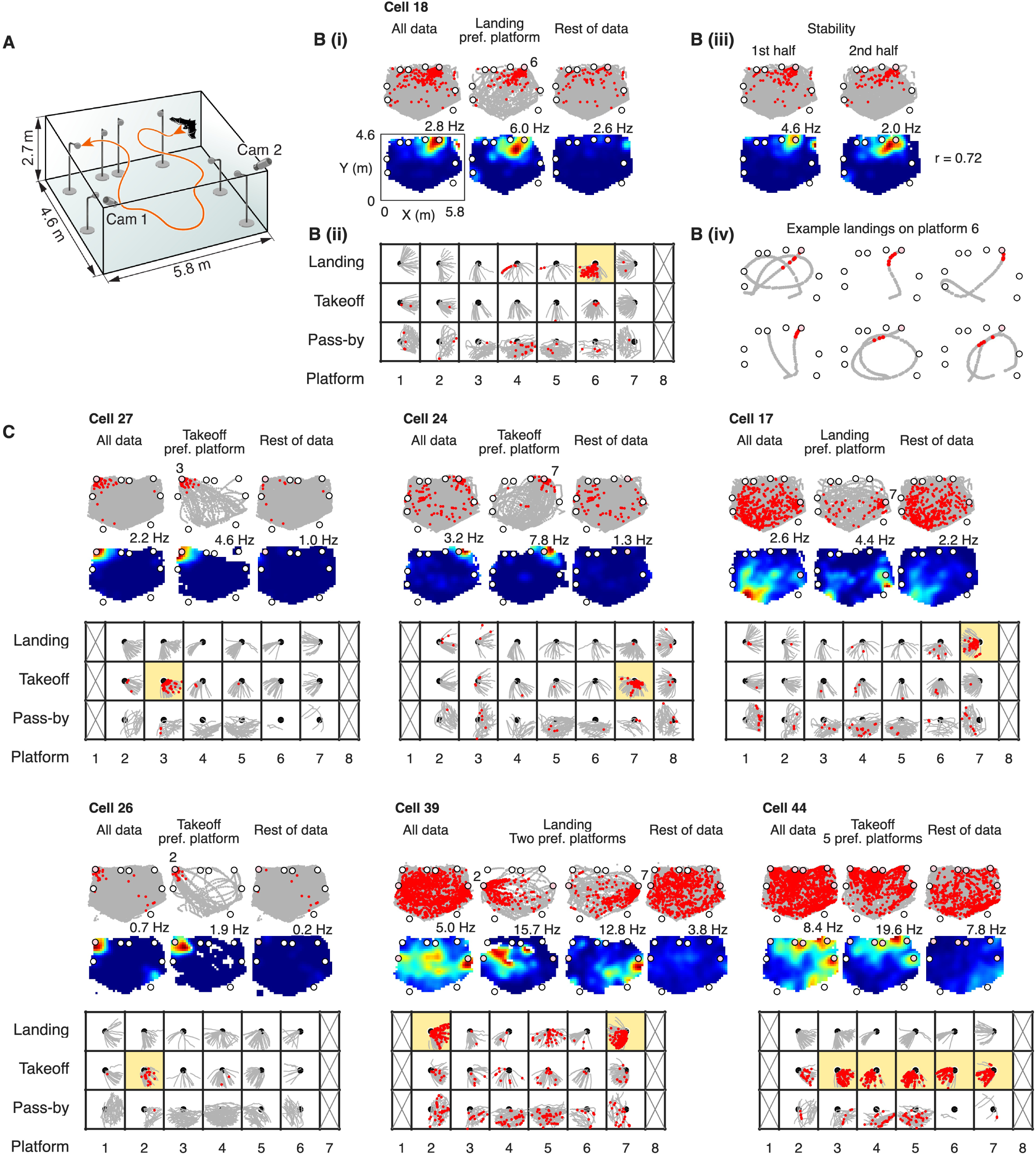
Experimental setup, and example cells exhibiting action-specific spatial selectivity. **(A)** Experimental setup. Bats flew in a 5.8 × 4.6 × 2.7-m room. Between 6–11 rest-platforms were positioned at the periphery of the room. Food was placed on the rest-platform and rebaited throughout the session, such that food availability was pseudo-random and similar across platforms. Bats intermittently flew in the room, and landed on the platforms to eat and rest. Two cameras mounted in two of the room corners recorded the bat’s position. **(B)** Example of a position × action cell (cell 18). All panels show top view (XY). (i) Trajectories (gray) and spikes (red dots) (top row) and firing-rate maps (bottom row). Trajectories and firing-rate maps are plotted either based on all the flight data (left column); or based only on the flights to the significant platform (here, platform no. 6) and significant action (here, landing) (middle column); or based on all the other flights, that were *not* to the preferred platform × action (right column). Firing-rate maps were colored from zero (blue) to the maximal firing-rate (red, value indicated); the rightmost map was colored according to the range of the middle map, to allow comparison. White circles, landing-platforms (numbered clockwise starting from bottom-left); light pink, ‘pref. platform’, the preferred platform, namely the platform to which the neuron responded significantly. (ii) Significance matrix: flight trajectories and spikes within a 1-m radius from each platform, with data plotted separately for different platforms (columns) and different actions (rows). Yellow background in the matrix indicates significant firing for the specific combination of platform-position and action (Methods). Platforms in the matrix were ordered according to their arrangement in the room, from left to right (clockwise). Crossed squares (‘X’), platform outside camera coverage; empty gray squares, fewer than 5 flights for this action (not tested) (Methods) (iii) Stability of cell firing in the 1^st^ half of the session (left column) versus 2^nd^ half of the session (right column). Shown are spikes overlaid on trajectories for these two halves (top), and the corresponding firing-rate maps (bottom; each map was colored from zero [blue] to the maximal firing-rate of that map [red, value indicated]). The Pearson correlation between these two maps was high (*r* = 0.72). (iv) Expanded view showing six individual flights of landing on platform 6. **(C)** Additional six example cells that coded for a specific platform-position under a specific action (takeoff or landing). Plotted as in panels **B**(i)-(ii). Cell 39 coded for landing on two platforms (2 and 7, both in light pink), and a middle panel is shown for each. Cell 44 coded for takeoff from five platforms (light pink); its middle panel pools the flights from all five, and ‘Rest of data’ excludes all five.

In addition to the grid cells, head-direction cells, and border cells previously reported in this dataset ^7^, we identified neurons that exhibited a spatially-confined firing field near a rest platform (examples: Figures 1B(i) and 1C; Figure S2). Different cells fired near different platform-positions. Surprisingly, these fields exhibited activity only when the bat performed a directed action – landing or takeoff – but not when it passed-by through the same location at random. For example, the neuron in Figure 1B fired when the bat landed on platform 6, but not when it took off from that platform or flew past it. Thus, the same location was represented differently depending on the bat’s action (see Figure 3D below). To determine whether firing-rates were significantly elevated at a particular platform-location during a specific action, we defined a “vicinity sphere” with a 1-m radius around each rest-platform. This radius captured the distance over which most of the change in flight speed occurred during landing and takeoff (Figure S3). For each combination of platform and action, we compared the number of spikes the neuron emitted within the vicinity sphere on each flight with the number expected under a purely positional code based on the mean firing-rate during pass-by flights through the same sphere (Methods). We used a Poisson-based method adapted from ref. ^17^, which compares the number of spikes on each pass through a firing-field with the number expected from the average firing-rate (based on the firing map) – which allowed us to test each platform and action combination separately, rather than the firing-rate map as a whole. Because the expected count was based on random flights through the same location, this test asks specifically whether firing at that location increases during a directed action, compared to random flights (pass-by). Significance was assessed by a paired one-sided *t*-test across flights (*p* < 0.05; Bonferroni-corrected for the number of platforms × actions combinations). Overall, 44 of the 170 neurons (26% of cells) exhibited significant position × action coding (Figure 1B-C, Figure S2), indicating that this is a prevalent signal in the MEC.

### Position × action coding is sparse, localized, and stable

The position × action code was highly selective. Two-thirds of the significant cells (29/44 cells, 66%) coded for a single combination of platform and action, out of the 12–22 possible combinations per session (Figures 2A cells 1–29; Figure 2B; examples: Figure 1B cell 18 and Figure 1C, cells 27, 24, 17, 26). Almost a third of these cells (13/44, 29.5%) coded for two combinations (Figure 2A, cells 30 – 42; examples: Figure 1C, cell 39), and only 2 cells (4.5%) coded for more than two combinations (see Figure 1C, cell 44). Accordingly, each cell coded for only a small fraction of the available combinations, indicating that the code was sparse at the single-cell level (Figure 2B-D; Methods). This selectivity held even in neurons in which the position × action signal was superimposed on broader background firing (Figure 1C, cells 17, 39). The number of significant platform-positions per neuron did *not* increase with the total number of platforms in the room (Figure 2C; Spearman correlation: *ρ* = 0.01, *p* = 0.94), consistent with each cell coding for one or a few combinations of position × action, not a fixed *fraction* of available combinations. Different cells coded for different platform-action pairs, including cells recorded simultaneously (Fig. 1B-C: cells 17-18 were simultaneously recorded). Although our recordings capture only a small subset of the MEC population, this diversity of responses suggests that the population as a whole may represent the full range of behaviorally possible combinations.

**Figure 2.**
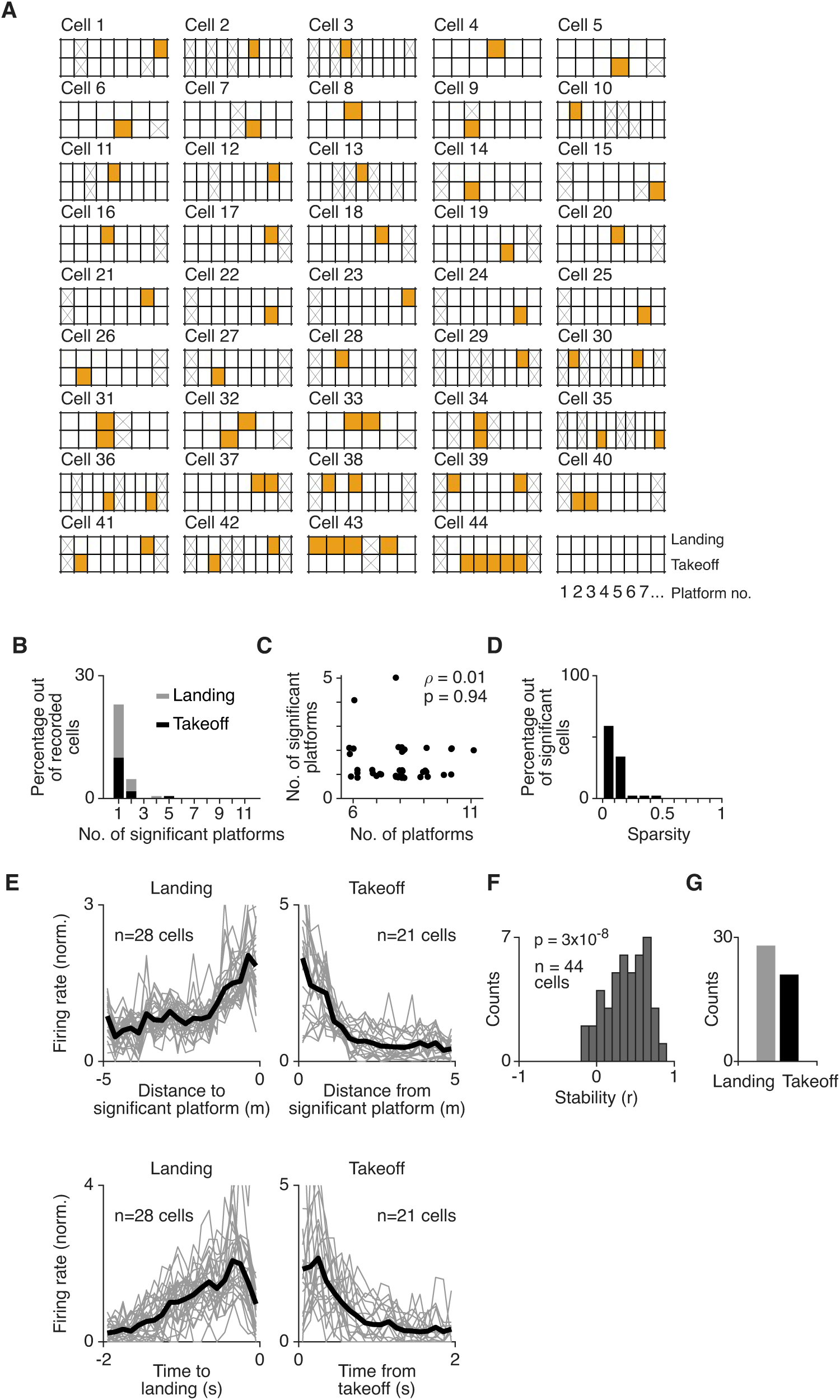
A sparse code for position × action: cells mainly coded for one action in one position. **(A)** Significance matrices for all the significant cells (*n* = 44). For each neuron, matrix columns: platforms; matrix rows: actions (landing and takeoff). An orange square indicates a combination of action (row) and platform-position (column) which exhibited a significant increase in firing (*p* < 0.05, Bonferroni-corrected for the number of platform-positions × actions) – indicating significant coding of position × action. Cells were ordered by the number of significant combinations of platform-positions × actions (top: cells selective to only one position × action). Crossed squares (‘X’): platform-actions that were not analyzed (platform outside of camera view, or action with fewer than 5 flights). **(B)** Histogram of the number of significant platforms per neuron, separately for different action types (gray, landing; black, takeoff; stacked bars; y-axis, percentage out of all the recorded cells [*n* = 170] with that particular number of significant platforms). Note that most cells fired significantly only near one platform (with different platforms for different cells: see panel **A**). **(C)** Scatter plot of the number of significant platforms versus the overall number of platforms in that session. The number of significant platforms did not increase with the number of platforms in the room (Spearman correlation: *ρ* = 0.01, *p* = 0.94) – suggesting that these cells usually code for only one or a few positions, and *not* a fixed percentage of positions (percentage out of all the relevant or interesting positions in the environment – such as landing-platforms). A small jitter in both axes was added for display purposes only. **(D)** Sparsity of position × action coding. For each significant cell (n = 44), the number of significant platform-actions divided by the number of platform-actions tested for that cell (landing and takeoff at each valid platform). **(E)** Firing rate as a function of the distance from significant platforms (top; distance along the trajectory), or time before landing/after takeoff (bottom), plotted separately for different actions: landing (left) and takeoff (right). Light gray lines: different cells; the curve shows the mean firing-rate of the cell for all the flights to significant platforms, normalized separately for each cell by the cell’s mean firing-rate across all distances or all times (*n* _landing_ = 28 cells; *n* _takeoff_ = 21 cells; each cell includes only distances with data from ≥ 10 flights). Black line, population mean firing-rate of all cells (shown only for distances [top] or times [bottom] with data from ≥ 10 cells). Y-axis was clipped for display purposes only. Note that the increase in firing was localized in space near the significant platform (top: see the peak at short distances from the significant platform), and was localized in time in the last second before landing and the first second after takeoff (bottom). **(F)** Firing stability. Histogram of Pearson correlation *r* of each cell’s firing-rate maps for the first half versus second half of the session (Wilcoxon signed rank test versus zero: *p* = 3×10^−8^; *n* = 44 cells). **(G)** Number of cells coding for landing or takeoff. Out of 44 cells, 28 cells responded to landing and 21 cells responded to takeoff, in at least one platform (5 cells responded to both landing and takeoff); there was no significant difference in fraction of cells coding for landing vs. takeoff (McNemar’s test: χ^2^ = 0.92, *p* = 0.34).

Firing was tightly localized around the platform, in both space and time. Position × action firing increased sharply as the bat approached the significant platform during landing, or decayed as it moved away after takeoff (examples: Figure 1B-C; population: Figure 2E. The spatial extent of increased firing (Figure 2E, top) matched the 1 m vicinity-sphere used for statistical tests, which was independently based on the distance over which the bats increased and decreased their speed over takeoff and landing (Figure S3). By contrast, the 126 neurons without significant position × action tuning showed no comparable increase in activation near platforms (Figure S4).

The encoding of position × action was robust. First, the firing remained stable throughout the recording: firing-rate maps computed from the first and second halves of the session for each cell were positively correlated (example: Figure 1B(iii); population: Figure 2F; Wilcoxon signed-rank test on correlation values versus zero: *p* = 3×10^−8^; *n* = 44 cells). Second, the firing was reliable across flights: spiking occurred in the majority of flights to the preferred combination of platform × action (median across cells: spikes occurred within the vicinity sphere on 70% of flights of the preferred combination). Third, position × action cells were found in all 3 bats, comprising 28% (23/82), 45% (17/38) and 8% (4/50) of the neurons recorded in each bat (Figure S5).

Similar fractions of cells coded for landing (28/44, 64%) and takeoff (21/44, 48%), with 5 cells coding for both actions (Figure 2A,G; McNemar’s test comparing proportions for landing vs. takeoff: χ² = 0.92, *p* = 0.34). This balance argues against a simple predictive reward signal, which would be expected to occur mainly during landing, when the bat approaches food and rest – and *not* during takeoff when it leaves the rewarding location.

### Head-direction and speed tuning do not explain action-specific spatial coding

Next, we tested whether the observed firing patterns could be explained by alternative spatial variables, testing one variable at a time, because the limited sampling of directed flights did not allow the use of a joint model. We began with head-direction. Because the platforms were located near the walls, bats approached and left each platform within a limited range of head-directions. This behavioral coupling could therefore make a pure head direction cell appear as if it was coding for position × action. Conversely, a genuine position × action neuron would appear tuned to head-direction simply because the bat flies in a limited range of directions as it performs that action at that platform. When a large share of a cell’s spikes is fired during its preferred action, its head direction tuning across the whole session resembles its tuning at the preferred platform × action (e.g., Figures 3A-B, middle: note the similarity between the cell’s head-direction tuning curve created from the entire data (red) and the tuning curve created only from significant platform × action data (yellow)). To test whether this directional tuning reflects a cell’s head-direction tuning or the bat’s behavior, we compared, for each significant platform × action combination, the head-direction distribution of the spikes during the action to the bat’s behavior (time spent) during the same behavior and at the same platform (Figure 3A-B, middle, blue curve). If the cell were tuned to head-direction, its tuning would be narrower than the behavior. Instead, the two distributions were equally wide (population: Figure 3C; width at half height of von Mises fits, median 74° for spikes versus 78° for behavior; Pearson r = 0.80, slope 1.05; n = 64 platform × action combinations), indicating that the apparent head direction tuning stemmed from the bat’s behavior. Moreover, these cells did not appear to be pure head-direction cells, because their firing was spatially-localized: a pure head-direction cell would be expected to fire *throughout* the room whenever the bat is in the preferred head-direction, whereas action-specific cells fired predominantly at the vicinity of a platform position, and the firing was *not* distributed throughout the room (examples – Fig. 3A-B, right panel: compare red and black dots). Furthermore, some cells with >1 significant platform fired in different head directions at different platforms (example: Fig. 1C, cell 39, landing to platforms 2 versus 7), suggesting that these are not classic pure head-direction cells.

**Figure 3.**
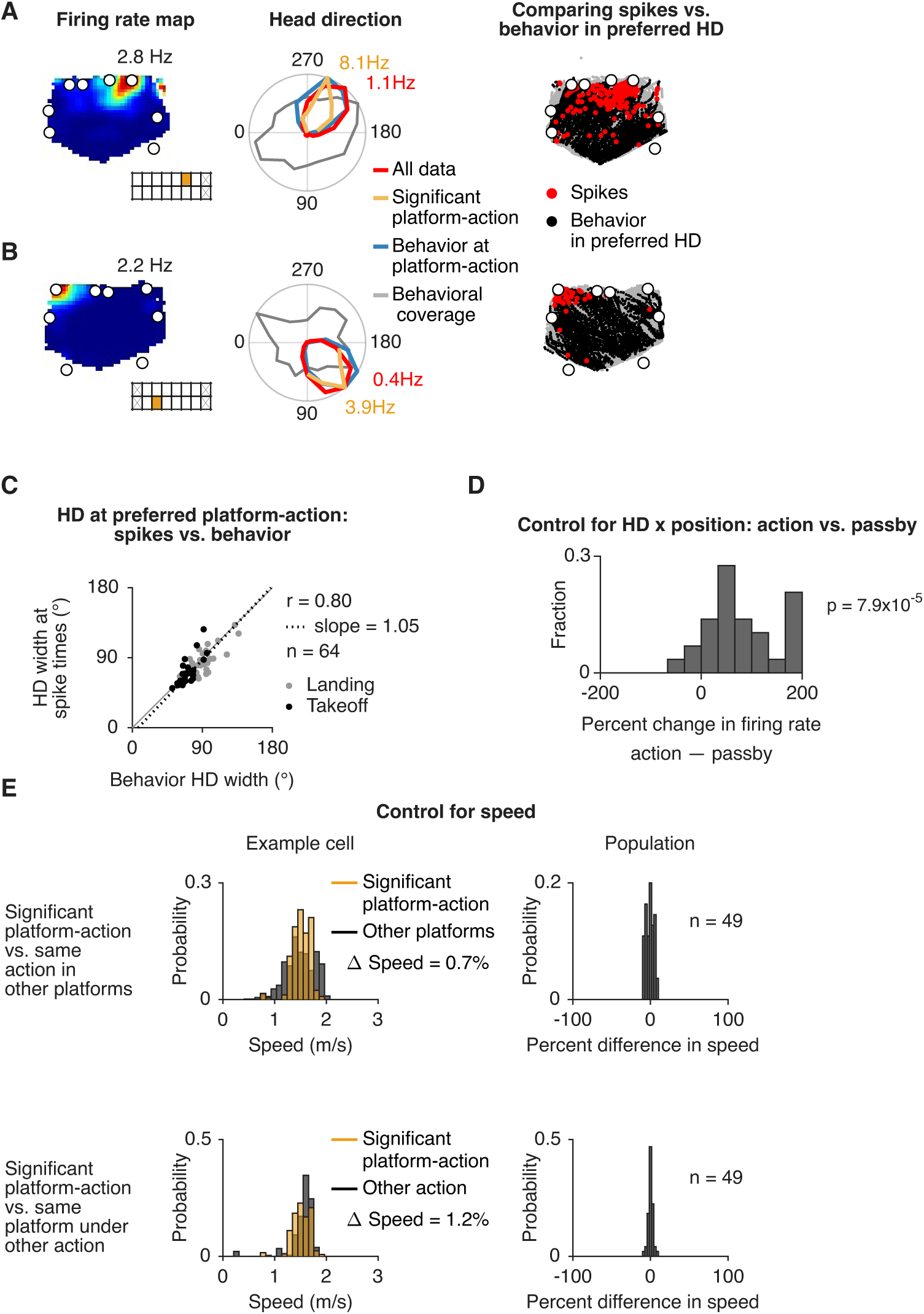
Action-specific spatial coding could not be explained by head-direction tuning or speed tuning. **(A and B)** Examples of two cells that fired in specific head-directions, but which were *not* head-direction cells. Left: firing-rate map, and significance-matrix (inset). Middle: head direction tuning for the entire data from this cell (red tuning curve) and for the data from the preferred combination of platform-position × action (yellow tuning curve); blue, behavioral coverage of the bat during the preferred platform-position × action in the vicinity sphere; gray, behavioral coverage during the entire session. Right: top view of the room, showing real spikes (red dots), and behavioral positions in which the bat was in the head-direction (HD) corresponding to the cell’s directional tuning (black dots, denoting the behavioral positions within the width [at half-height] of the directional tuning-curve); overlaid on the behavioral coverage (gray). Examples A-B are cells 18 and 27 in Fig. 1B-C. **(C)** Head direction tuning width at the preferred platform × action, spikes versus behavior. For each significant platform × action (n = 64), the width at half-height of the head direction distribution of the spikes (y axis) versus that of the behavior (x axis), both within the vicinity sphere during the preferred action (von Mises fits, Methods). Gray, landing; black, takeoff. Dotted line, total least-squares regression (slope = 1.05); Pearson r = 0.80. The head direction tuning of spike activity was as wide as the head direction tuning of the behavior itself, indicating that the tuning reflects the bat’s behavior at the platform. **(D)** Control for head-direction × position. Histogram of the percent change in firing-rate at the significant platform, between significant action flights at that platform and pass-by flights near the same platform – i.e. at the same location (within the vicinity-sphere) – and within the same head-direction range (percent change = [action – pass-by] / [(action + pass-by)/2) ×100, that is, the difference divided by the average firing); The head-direction range was defined by the width at half-height of the directional tuning curve for the significant action at that platform; we included in this analysis only platform × action combinations with >1 second of data at this head-direction range in both conditions (n = 29 combinations in 22 cells; 25 landing, 4 takeoff). Wilcoxon signed-rank test on the differences between action and pass-by firing rates versus zero: *p* = 7.9×10^−5^. **(E)** Control for speed. Shown are two speed comparisons – Top: Comparison of speed in the neuron’s preferred position × action versus the same action at all other platform-positions. Bottom: Comparison of speed in the neuron’s preferred position × action versus the same position at the other action. Left column: example neuron, (cell 18) corresponds to the cell in panel **A**; this neuron showed a very small speed difference (Δ Speed = 0.7% for the top comparison, and Δ Speed = 1.2% for the bottom comparison). Right column: Population speed analysis. Histograms of percent difference of mean speed (Δ Speed) within each significant cell, when comparing the speed during flights to the significant platform minus the speed during flights to the other platforms, for the two types of comparisons described above (*n* = 49, comprising 28 cells which responded to landing and 21 cells which responded to takeoff).

Alternatively, the cells could conjunctively encode position × head-direction (rather than position × action). Two observations argue against this: First, some cells coded for both landing and takeoff at the same platform (Figure 2A, cells 31 and 34), two actions performed at the same location but in almost opposite head directions. Second, we compared the firing-rates at the same location and in the same head-direction during action versus the pass-by flights, restricting the analysis to directions within the width-at-half-height for each cells’ tuning curve for the preferred combination (Figure 3D; Methods). This comparison thus controlled for position (as the firing-rate was computed at the same position: the vicinity-sphere) and also controlled for head-direction (as the firing-rate was computed at the same head-direction). We found that the firing-rates were nevertheless substantially higher for the action-flights compared to the pass-by flights, for the same position and head-direction (Figure 3D; median increase 66%; Wilcoxon signed-rank test compared differences between action and pass-by firing rates to zero: *p* = 7.9×10^−5^) –– indicating that position × head-direction tuning cannot account for the observed selectivity.

Finally, we asked whether speed differences might account for position × action selectivity. Because landing and takeoff are slower than regular foraging flights, and since the MEC contains cells that code for speed ^18^, the observed specificity in firing may potentially be explained by speed tuning. To test this, we performed two speed comparisons (Figure 3E). First, we compared the bat’s speed during the same action but at different platform-positions (i.e., landing on the cell’s preferred platform versus landing on non-preferred platforms; and similarly for takeoff; example cell: Figure 3E, top-left). We found that the behavioral speed differences were very small: The median absolute speed difference across all cells was 4.5% (Figure 3E, top-right; *n* = 49) – much lower than the speed sensitivity of speed-cells in MEC ^18^ (*t*-test compared to zero: *p* = 0.25). Second, for each cell we compared the bat’s speed in the significant platforms under the significant action versus the same platform under the other action (example cell: Figure 3E, bottom-left; population: Figure 3E, bottom-right; *n* = 49). Again, we found very small speed differences (Figure 3E, bottom-right: *t*-test compared to zero: *p* = 0.67; median absolute speed difference across all cells: 1.7%). These results indicate that variations in speed cannot explain the position × action conjunctive selectivity seen in bat MEC neurons.

### Position × action cells are more prevalent in deep layers of MEC

The MEC funnels information flow between the hippocampus and the neocortex: The neocortex projects to the superficial layers of MEC, which send projections to the hippocampus. The hippocampus then sends information to the deep layers of MEC, which in turn project back to the neocortex (Figure S6A) ^12,13^. Given these distinct pathways, we asked which MEC layers contain the position × action signal. To address this, we restricted our analysis to cells whose recording layer could be determined histologically (130/170 neurons) (Figure S6B; Methods). Of these, 48 neurons were recorded in the superficial layers, and 82 neurons in the deep layers. Position by action cells were more prevalent in the deep layers (23/82, or 28%) than in the superficial layers (4/48, or 8%) (see Figure S6C; χ^2^ test: *p* = 0.0075). Because deep and superficial layer recordings were obtained in different bats, this comparison cannot fully distinguish an effect of layer from a difference between animals. With this caveat, the prevalence of position × action cells in the deep layers – where the hippocampal output reaches MEC – suggests that the spatially localized position × action signal in the MEC may be shaped by the spatially-localized hippocampal place signal.

### Position × action coding reflects compositional low-dimensional spatial maps under flexible behaviors

Our discovery of action-dependent spatial representation in the MEC has important implications for reinforcement-learning (RL) theories of navigation. In RL, an agent uses a spatial representation to plan its trajectories and choose its action^19^. Previous studies showed that the low-dimensional decomposition of hippocampal population activity yields hexagonally-periodic components akin to grid cells ^14–16,20,21^. That is, grid cell firing patterns resemble the principle components of hippocampal place-cell population activity, reflecting the spatial covariance structure of hippocampal representations in a low-dimensional code (Methods). Importantly, these studies assumed that the agent moves homogenously and randomly across space (a random walk), so the resulting grid represents only this kind of behavior. Real-world navigation, however, also includes directed actions at specific locations, such as landing and takeoff in bats. Predictive maps such as Successor Representation (SR) have been computed for biased or directed movement ^22^, but then the entire map changes: place fields become skewed against the direction of travel ^22,23^ and the grid-like components change as well ^15^. Such a map would have to be relearned for each new pattern of movement, undermining the flexibility required for natural behavior. This leaves a gap between RL theories of spatial representation and the demands of natural behavior: it remains unclear what representation an agent can use while it performs a directed action, one that would allow it to switch between random and directed movement (for example, from random flight to landing on a specific platform), without relearning its map. Position × action cells are a natural candidate to bridge this gap: they reside in the MEC alongside grid cells, and they code space only during a specific action. We therefore hypothesized that they provide a low-dimensional representation of directed actions that operates compositionally together with the grid representation of random movement.

To address this, we first reproduced previous findings in which the low-dimensional decomposition of the hippocampal map generated by a homogeneous random-walk transition matrix yielded hexagonally-periodic components ^14–16^ (‘neurons’; Figure 4A-B; shown are three example decomposition components; Methods). We then extended this framework of ref. ^16^ in two ways. First, we made the transition matrix non-homogeneous by adding directed movement: around each platform, transitions pointed toward the platform during landing and away from it during takeoff (Figure 4C; Methods). Second, we allowed the decomposition to represent random-walk and directed movement together (Figure S7A). Half of the decomposition components were fixed to the random-walk solution (resulting in grid-like components like in Figure 4B), while the other half were free to adapt to the directed transitions, with two free components calculated under each combination of platform and action (Figure S7A, right side; see Methods). This design reflects what is known about the MEC: grid cells are an established part of the MEC code ^1–7^, and their firing pattern is stable across rapid changes in behavior; We therefore kept the grid components fixed. The design does not, however, specify what the other decomposition components look like: the shape of the free components was determined only by the existence of the directed transitions. Thus, whereas the fixed grid population is part of the model, the localized and action-specific firing of the free components, and their match to our recorded cells (see below), are results of the model. We could therefore ask what low-dimensional representation emerges alongside grid cells when the animal performs directed actions.

**Figure 4.**
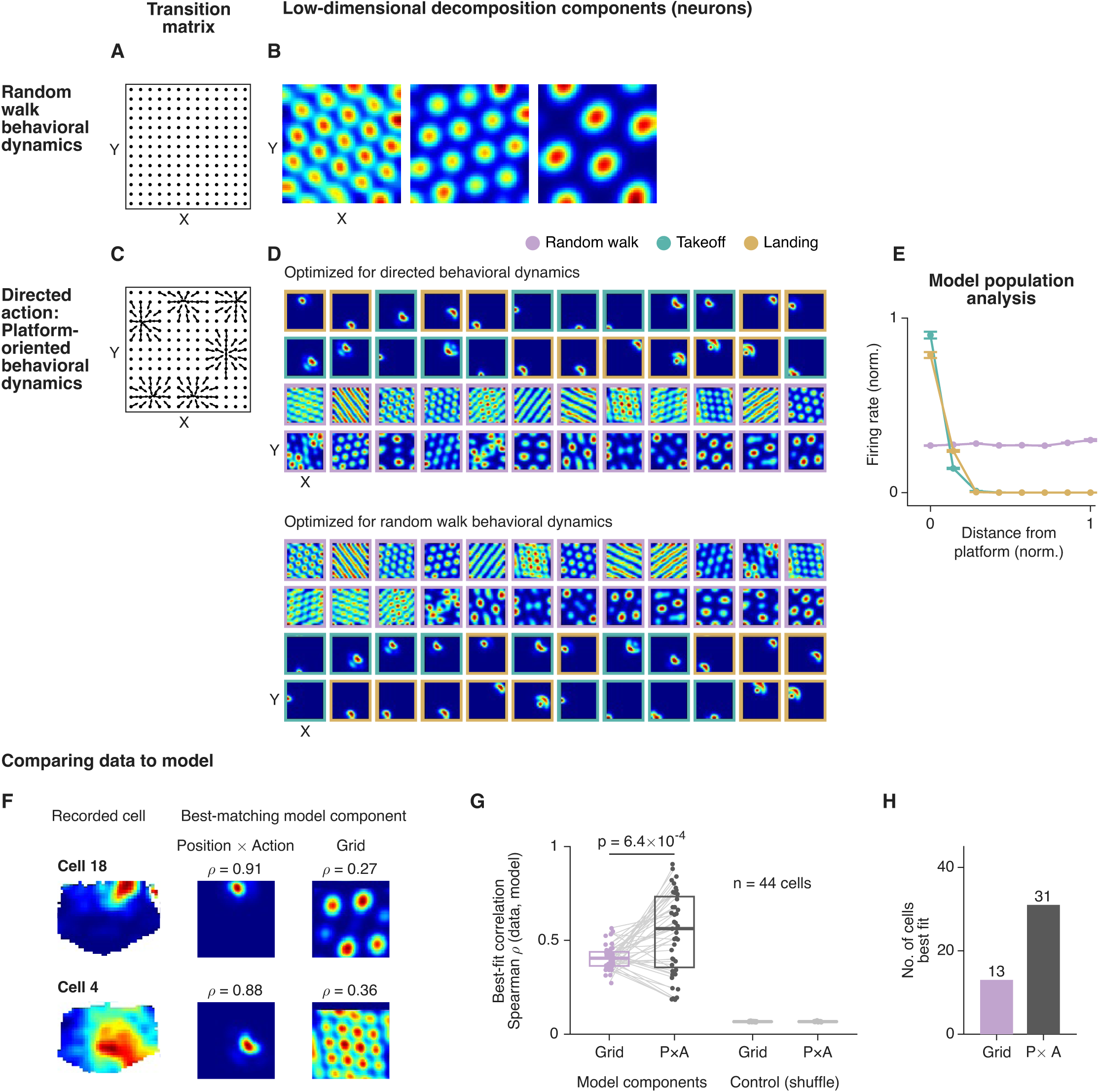
Theoretical analysis: low-dimensional decomposition of the hippocampal map generated by the movement transition-matrix of different behavioral states resembles MEC firing patterns. **(A and B)** Random-walk behavioral dynamics. **(A)** Homogenous transition matrix: Shown is an illustration of the vector field comprising a uniform behavioral structure of random walk behavior, with uniform and isotropic transition probabilities throughout the environment. **(B)** Three example components comprising the low-dimensional decomposition of the transition matrix in **A**, reflecting a homogenous behavioral structure, shown in order of increasing spacing between fields. The components exhibit periodic spatial firing. When constrained to non-negative values, they manifested hexagonal patterns, akin to the hexagonal firing patterns of grid cells. **(C and D)** Directed-action: platform-oriented behavioral dynamics. **(C)** Non-homogeneous transition matrix: Shown is an illustration of the vector field comprising a transition matrix of directed movement towards six platforms – either during landing (attractive force towards the platforms) or during takeoff (repulsive force away from the platforms). Shown is a superposition of the six vector-fields for landing to these six platforms; additional six vector-fields were used for takeoff. **(D)** Components comprising the low-dimensional decomposition of the behavioral structure for directed movement (yellow frame: computed under landing behavior; turquoise frame: under takeoff behavior; *n* = 12 for landing and *n* = 12 for takeoff, computed in groups of two components for each platform-position × action), and for random walk (purple frame, *n* = 24). In the model, these components (MEC ‘neurons’) reconstruct the activity of a hippocampal place-cell population whose spatial structure is set by the transition matrix (Methods). The spatial components (‘neurons’) for the directed movement exhibited localized activity near the platform, akin to the action-specific positional cells that we reported here in MEC. The spatial components (‘neurons’) for random walk exhibited periodic activity with hexagonal structure, akin to grid cells. Top matrix: *all* the components of the low-dimensional decomposition (*n* = 48; Methods), ordered by their contribution to explaining directed movement. The group of components whose removal lost more variance is shown first (removing all position × action components lost 10.5% of the variance, removing all grid components lost 5.9%). Within each group components are ordered by the fractional residual variance (FRV) with respect to directed movement (the increase in unexplained variance of the modeled hippocampal activity when that component is left out. A larger increase means the component contributes more; Methods). Bottom matrix: the same components ordered in the same manner with respect to random walk movement (removing all grid components lost 12.2% of the variance, removing all position × action components lost 7.4%). Components are shown after smoothing with a Gaussian kernel (σ = 5% of the arena width), as in F **(E)** Model population analysis. Population analysis of all the components (*n* = 48 components [neurons], see Methods): shown is the firing-rate as a function of distance from platform (error-bars, mean ± SEM, computed in 8 equal distance-bins; results remained similar for other binning; distance [x-axis] normalized to the maximal possible distance in the room; firing-rate [y-axis] normalized to the maximal firing-rate across all components). Components corresponding to directed movement exhibited increased firing close to the platform (see yellow and turquoise lines; *n* = 12 components [neurons] in each line) – akin to the experimentally recorded position × action cells. Components corresponding to random walk exhibited periodic firing homogeneously across all space, without concentrating the firing near the platforms (see purple line; *n* = 24 components [neurons]) – akin to grid cells. **(F to H)** Comparing data to model. **(F)** Two example recorded cells (cell 18 and 4, numbered as in Figure 1) and their fit to model components. Left – each cell’s firing rate map; Two right columns - Best matching model components per cell, calculated using Spearman correlation; Middle – Best matching position × action component out of 24; Right – best matching grid component out of 24. Model components were smoothed with a Gaussian kernel (σ = 5% of the arena width) and shifted by up to about 10% of the arena in each direction to find maximum correlation. **(G)** Best fit Spearman correlation of each recorded cell (n = 44) with the 24 grid and 24 position × action components (Model components, left). Same analysis, using components with shuffled pixels (Control (shuffle), right). Gray lines connect values of the same cell; Boxes – median and interquartile range. **(H)** Number of recorded cells whose best match was a grid component (n = 13) or a position × action components (n = 31).

We found that under directed actions, the free low-dimensional components developed localized spatial firing near the platforms, that resembled position × action cells (Figure 4D). This localization was not imposed by the model. Ranking all 48 components by their contribution to hippocampal activity, measured by the fractional residual variance (FRV, analogous to explained variance; Methods), revealed that the leading components depended on the behavior: under directed non-homogeneous behavior, the takeoff and landing components ranked highest (Figure 4D, top, first two rows), whereas under random-walk behavior the grid-like components ranked highest (Figure 4D, bottom, first two rows; shown here are *all* the components of the low-dimensional decomposition [*n* = 48]). Moreover, all directed-action components exhibited localized firing near their platform (Figure 4D, yellow and turquoise frames; population: Fig. 4E, yellow and turquoise lines). By contrast, the grid components exhibited periodic uniform firing across space, without concentrating near the platforms (Figure 4D, purple frames; population: Figure 4E, purple line). Notably, the components were action-specific, with different firing patterns for landing and takeoff at the same platform (Figure 4D).

We next compared the model with the recorded cells. For each of the 44 position × action cells, we computed the Spearman correlation between its firing rate map and the map of each model component, allowing small spatial shifts. We then considered the best matching grid component and the best matching directed action component for each recorded cell (24 components of each type). The directed-action components closely resembled the firing maps of the recorded position × action cells (best-fit correlation up to 0.906; examples: Figure 4F). Across 44 cells, the match to directed-action components was higher than to grid-components (mean 0.54 vs. 0.41; Wilcoxon signed-rank test, *p* = 6.4×10^-4^; Figure 4G), and 31 of the 44 cells (70%) were best matched by a directed-action component (Figure 4H). Correlations with spatially shuffled components (pixels randomly permuted) were close to zero (mean 0.07 for both; Figure 4G).

Overall, these theoretical results suggest that given grid cells, which provide the low-dimensional representation of space during random movement, the low-dimensional components that emerge alongside them under directed actions resemble position × action cells. Thus, the MEC may provide a compositional, behavior-dependent low-dimensional representation of space. In this framework, the grid population is always active, whereas position × action components are flexibly recruited during directed actions at relevant locations (see Figure S7B). Because the two populations are combined linearly, switching between random and directed movement would not require relearning the map, only recruiting the relevant components. Such a code could therefore supports flexible, action-dependent switching between behaviors, and is consistent with the action-specific spatial signals that we observed experimentally in the MEC (Figs 1–3).

## Discussion

Here, we leveraged the bat’s natural repertoire of switching between different behaviors and actions. We found neurons in the medial entorhinal cortex (MEC) coding for specific actions in positions. This suggests that the brain generates distinct spatial maps, each associated with different behavioral actions. These cells were found primarily in the deep layers of MEC, and their firing fields were confined to the vicinity of platforms – locations towards which the bats performed directed actions – with two thirds of the neurons firing near only a single platform (different platforms for different neurons). Critically, these firing-fields appeared only when the bat performed the relevant directed action (landing or takeoff) towards that platform: firing was higher during the action than during pass-by flights through the same position and in the same head direction (Figure 3D).

These neurons differ from previously reported entorhinal cell types –– namely, object cells in the lateral entorhinal cortex (LEC) ^24^ and object vector cells in superficial MEC ^25^ –– in two ways. (1) Object cells and object vector cells fire next to *all* objects. By contrast, 95.5% of the position × action cells reported here fired next to only one or two of the objects (platforms) - action combinations, with different cells firing near different platforms (Figures 1–2). (2) Object vector cells are found mainly in the *superficial* layers of MEC ^25^ (the layers that provide input *into* the hippocampus) – while the cells reported here were found mainly in the *deep* layers of MEC (the layers that receive input *from* the hippocampus).

Head-direction or speed tuning could not explain action-specific spatial firing (Figure 3). Nonetheless, we note that landing and takeoff differ from random foraging flight in multiple other aspects – e.g., the bat’s acceleration, motor plan, and visual inputs – all of which cannot be disentangled from the action, and are coupled together. For example, when a bat lands it executes the landing motor plan, and it receives a looming visual input from the platform. Consequently, it might be that the cells found here encode in fact position by motor plan, or position by acceleration, or position by visual input – rather than position by action. Importantly, however, all of these features are very similar across *all* the platforms, yet our cells fired selectively near only *one* of the platforms –– therefore, our data imply a strong spatial component.

The observed position × action selectivity cannot be explained by reward-related factors. Although the landing and takeoff actions are naturally coupled to reward (approaching and departing from rewarding sites), all platforms were equivalently rewarding, serving both as the only allowed resting locations and as source of small amounts of food in comparable amounts (small amounts of fruit mash, scrapes, etc.). The food was redistributed throughout the session, such that food availability was similar across platforms, and every platform contained some amount of food or remains at all times. Moreover, the amount of food was hardly visible to the bat prior to landing and licking, making it is unlikely that firing during the approach could reflect the bat’s perception of how much food was available. Landing also allowed the bat to rest, which itself is rewarding, and this rest-reward was the same on all platforms, making every landing rewarding to some degree. Yet, position × action cells fired near only one or few platforms (Figure 2D), a spatial specificity that is inconsistent with the spatial distribution of reward. Additionally, some neurons were active specifically during takeoff, e.g., when leaving the reward site, and similar fractions of cells coded for landing and takeoff (Figure 2G), further indicating that the activity pattern is not governed by reward availability.

Likewise, attentional differences are unlikely to account for the selectivity. All platforms were equally salient and equally likely to engage the bats’ attention, yet position × action neurons were selective for specific platforms. Furthermore, bats exhibit higher levels of attention during landing than takeoff, reflected in elevated echolocation click rates during approach ^26^, but the proportion of tuned cells was similar across both landing and takeoff (28/44 and 21/44 cells; McNemar’s test, *p* = 0.34).

The action-specific spatial signal was sometimes superimposed on less localized firing (e.g. Fig. 1C, cells 17, 39). Further, three of the cells were also found to be 3D grid cells, in which one of the firing fields was in the vicinity of a platform, and was action-specific. Importantly, however, we previously showed that the 3D grid pattern was not affected substantially by the firing next to the platforms^7^.

The position × action neurons were concentrated in the deep layers of MEC (Figure S6), although this comparison is confounded with difference between bats, because the deep and superficial layer cells were recorded from different bats (Figure S5). These are the MEC layers that receive input from the hippocampus (Figure S6A, left) – and therefore we proposed that the spatially-localized firing of these cells is inherited from hippocampal place cells. These are also the MEC layers that project out to the neocortex (Figure S6A, right) – and therefore we posit that the MEC sends low-dimensional action-specific spatial information to the neocortex.

While joint representations are common in the MEC ^27^, the coding for a specific position only during a specific action is a new finding. Importantly, it creates a very sparse code at the single-cell level: each cell coded for only a small fraction of the available position × action combinations (Figure 2D) – more sparse than previously considered in MEC. This raises a fundamental question: Why does the brain use a code that is so ‘wasteful’ in the number of neurons, instead of employing separate populations of pure ‘action cells’ and pure ‘positional cells’ and integrating their outputs to form a position-by-action signal? One possible explanation is that this conjunctive representation facilitates a flexible and *rapid* switch between action-specific spatial maps. Specifically, encoding position × action within a single neuron may allow for instantaneous readout, whereas integrating separate action and position signals requires a longer time window and is less suited for rapidly changing behaviors (see ref. ^28^ for further discussion of this point).

Our model suggests how position × action cells could support rapid switching between random and directed movement, depending on behavioral demands. The model generalizes previous RL accounts of grid cells ^14–16,20,21^: the same low-dimensional decomposition, previously applied to random movement, was here applied to a non-homogeneous transition matrix that included directed actions. This yielded components resembling position × action cells alongside grid cells, suggesting the MEC may implement a low-dimensional decomposition that flexibly adapts to different behaviors and actions. We propose that while grid cells encode space under random-walk behaviors, the position × action cells are recruited and are linearly combined with grid cells to encode space under directed behaviors (Figure 4, Figure S7). Moreover, because in this RL framework the MEC activity reflects the low-dimensional decomposition of hippocampal activity, this raises the prediction that hippocampal activity should also be non-homogenously distributed around platform positions –– and indeed, such over-representation of important locations by hippocampal place-fields was reported in several rodent studies ^29,30^.

Our model describes the representations in the MEC rather than the circuit that produces them. Within this scope, it relates to previous reports in which grid fields shifted gradually toward a reward location that was present repeatedly at a stable location ^31,32^. Because the reward location in those experiments was stable, embedding the approach movement bias directly into the map may be sufficient for relatively inflexible, but rewarding, behavioral control, as in this scenario. By contrast, when goals change from one flight to the next, and bats can decide on their landing location mid-flight, a representation that does not require relearning the map is needed. Our findings also relate to other reinforcement-learning accounts of how space and action are combined during navigation ^33^, suggesting that such a combination may already occur at a single cell level in the MEC.

Together, our findings suggest that the entorhinal map of space encodes locations according to how they are used. Position × action cells coded actionable locations, and did so only while the corresponding action was performed there. Through the deep-layer projection of the MEC to the neocortex, this action-specific spatial signal is well positioned to inform cortical circuits that plan and guide behavior. This view leads to several testable predictions. First, position × action coding should appear in other species and tasks, shaped by each animal’s natural actions. For example, in rodents foraging in an open arena for rewards whose location changes from trial to trial, MEC neurons may be selective for the approach to a particular pellet location. Second, because each cell coded only one or a few platform-action combinations, independently of the number of platforms in the room (Figure 2C), a newly introduced platform may be represented by recruiting additional position × action cells, rather than changing the grid code. Third, beyond the stable over-representation of important locations reported in rodents ^29,30^, hippocampal activity should become non-homogeneous around actionable locations specifically while the animal engages with it and performs a directed action toward or away from it. Testing these predictions in bats and rodents will help reveal how the brain links its map of space to the actions that animals perform in it.

In summary, we discovered here a new class of cells in the entorhinal cortex – exhibiting action-specific spatial coding. In the reinforcement-learning framework, these cells may complement grid cells: grid cells provide a global low-dimensional scaffold of space, and position × action cells add to that locally, so that the representation that flexibly serves the animal under ongoing behavior without being relearned. Within the reinforcement-learning framework, it has remained unclear what spatial representation an agent can use while it performs an action as part of flexible navigation, and such representations have lacked empirical support from brain recordings. Our experimental finding of position × action neurons in MEC fills this conceptual gap in the theoretical RL framework, and highlights the importance of an ongoing dialogue between RL theory and neuroscience.

## Acknowledgments

We thank A. Treves and M. Tsodyks for helpful discussions; S. Ray, S. Maimon and S. Palgi for comments on the manuscript; S. Kaufman, O. Gobi and I. Shulman for bat training; A. Tuval for veterinary support; C. Ra’anan and R. Eilam for histology; M.P. Witter for advice on histological delineation of MEC borders and MEC connectivity; B. Pasmantirer and G. Ankaoua for mechanical designs; and G. Brodsky and N. David for graphics. N.U. is the incumbent of the Barbara and Morris Levinson Professorial Chair in Brain Research. This study was supported by research grants to N.U. from the European Research Council (ERC-CoG – NATURAL_BAT_NAV), Israel Science Foundation (ISF 1319/13), Minerva Foundation, the Dr. Lou Siminovitch Laboratory for Research in Neurobiology, Dorraine S. Schwartz, and Debra and Paul Sagues; and by the André Deloro Prize for Scientific Research and the Kimmel Award for Innovative Investigation to N.U.

## Supplementary Figure Legends

**Figure S1. Flight in the center of the room was consistent with a random walk**

Flight direction across the room, pooled over all sessions (n = 56 sessions from 3 bats). The room was divided into 50 × 50 cm bins. For every video frame in flight, we took the direction of movement to the next frame and assigned it to the bin of the current position. In each bin, we computed the Rayleigh vector length of these direction. Each session’s flights were split to two groups by their order. Left, first half of the flights in each session; right, second half. The vector length was close to 0 in the center of the room, consistent with random flight, and higher near the walls, where platforms were placed and flights were directed (takeoff and landing). White, no data.

**Figure S2. Additional examples of** position × action **cells.**

Plotted as in main Fig. 1C (light pink circles, significant platforms). These examples are taken from 2 bats. Cells 22 and 23 were recorded simultaneously. In cells 4 and 11 the preferred platform was a net on the wall. In the significance matrices, crossed-out squares (‘X’) indicate platforms not analyzed (outside camera coverage); light gray squares, not tested, <5 flights for this action; a platform with neither action tested is gray in all three rows.

**Figure S3. During landing and takeoff, bats changed their flight speed within about 1m of the platform position.**

Mean flight speed as a function of the distance from the platform for (A) landing and (B) takeoff, pooled over all valid flights to all valid platforms. Speed was computed from consecutive video frames, and is shown for flight-epochs only, without rest epochs (hence the speed does not go down to zero); distance is the three-dimensional distance from the platform center, binned into 5 cm bins. Most of the change in speed – increase in speed during takeoff and decrease in speed during landing – occurred within about 1m from the platform (marked with vertical dashed line); therefore we used 1m as the radius of the ‘vicinity sphere’ around the platform, for quantifying the neuron’s localized firing around the platforms (Methods).

**Figure S4. No localized firing near platforms in non-significant cells.**

Firing rate as a function of the distance from the tested platforms (distance along the trajectory), in non-significant cells. Plotted separately for different actions: landing (left) and takeoff (right). Light gray lines: different cells; each gray curve shows the mean firing-rate of the cell for all the flights to all tested platforms, normalized separately for each cell by the cell’s mean firing rate across all distances (*n* = 126 cells; each cell includes only distances with data from ≥ 10 flights, and the population mean includes only distances with data from ≥ 10 cells). Black line, population mean across cells. Y-axis was clipped for display purposes only. Note that there is *no* comparable increase in firing-rate near platforms (compare to Figure 2E, which shows the significant platforms).

**Figure S5. Position × action cells per bat.**

Shown are the two bats with the largest number of position × action cells; the third bat had 4 significant cells out of 50 (8%, all landing).

**(A)** Histogram of significant platforms per cell, for each bat (gray, landing; black, takeoff; stacked bars; plotted as in Figure 2B.

**(B)** Number of cells coding for landing or takeoff in each bat, plotted as in Figure 2G. Bat 1: 23 out of 82 cells were significant (28%, 12 landing, 12 takeoff, 2 both). Bat 2: 17 of 38 cells were significant (45%, 11 landing, 9 takeoff, 3 both).

**Figure S6. Position × action cells were more prevalent in the deep layers of MEC.**

**(A)** Schematic of the MEC-hippocampal loop via which the MEC connects the hippocampus with the neocortex. The neocortex projects to the superficial layers of the MEC, which project to the hippocampus, and the hippocampus in turn projects back to the deep layers of the MEC – where we found most of the position × action cells.

**(B)** Histology: recordings were made in both the superficial layers of MEC (example: left panel) and in the deep layers of MEC (example: right panel). Scale bar, 1000 μm; the same scale bar applies to both images.

**(C)** Percentage of significant cells out of the cells that were recorded in superficial and deep layers, and that had good histology that allowed identifying the layer of the recording: 4/48 cells (8%) were significant in the superficial layers, and 23/82 (28%) were significant in the deep layers of MEC (χ^2^ test, *p* = 0.0075). The superficial and deep layer cells were recorded in different bats, so this comparison cannot separate between different layers and different bats.

**Figure S7. Schematic showing compositional readout of different sub-populations of low-dimensional components under non-homogeneous behavioral dynamics (directed action toward platforms).**

**(A)** Schematic showing different sub-populations of low-dimensional components. Random walk movement is represented by grid cells (*G,* purple); and directed actions in actionable locations are represented by position × action cells (*A*; with multiple subpopulations of cells, each representing one combination of position × action (e.g. a subpopulation for takeoff from platform 1 (turquoise), or landing on platform (yellow; colors as in Figure 4). These subpopulations construct the low-dimensional decomposition of the hippocampal population activity *P*, through connections *W*. In our framework, the decomposition components are split into two halves: half are grid cells and half are position × action cells (two for each combination of platform and action; *M*, number of platforms; Methods).

**(B)** Example of a compositional use of different subpopulations of low-dimensional decomposition components. Top: depicted is the population activity vector of MEC cells across different behaviors, as different subpopulations of cells are flexibly recruited sequentially (colored circles, active cells; light gray circles, inactive cells). Bottom: schematic example of a flight that starts with a takeoff from platform 3, continues to a random-walk flight, and ends with a directed landing on platform 7. Line colors show the active populations: grid cells (purple) throughout the flight, together with takeoff cells (turquoise) during takeoff part of flight and landing cells during landing. The bat changes its behavioral dynamics flexibly throughout the flight, and the spatial representation changes accordingly, with different low-dimensional decomposition-components being recruited.

## Methods

### Subjects and behavioral setup

Three adult male Egyptian fruit bats (*Rousettus aegyptiacus*, weights 160–170 gr) were included in this study. We previously reported on grid cells, head-direction cells, and border cells in these recordings ^7^ – and here we report on a new class of neurons that we discovered. The bats were trained to fly in a large flight room (5.8 × 4.6 × 2.7-m), and they extensively covered large distances in each session ^7^. The bats were trained to land on 6–11 platforms that were scattered around the periphery of the room. All platforms were identical, and consisted of a felt-covered sphere with a 12-cm diameter, mounted on a pole – which allowed easy landing and takeoff. Small pieces of fruit and fruit mash were randomly distributed on the platforms and redistributed repeatedly throughout the session, supplying food similarly across platforms. In one bat we changed one of the platforms to be a 1×1-m net. Experiments were done under dim light (illuminance: 3 lux) – this provides plenty of light for these highly-visual bats ^34,35^. Each recording session began and ended with a 5-min sleep session, during which the bat was put inside the flight room in a small cage. These sleep sessions allowed later to verify that neurons were recorded stably throughout the entire behavioral session, including the pre and post sleep sessions. The flight session in-between these two sleep sessions typically lasted 50–90 min. All experimental procedures were approved by the Institutional Animal Care and Use Committee of the Weizmann Institute of Science.

### Surgery and recording techniques

When a bat reached a sufficient level of training, it was implanted with a four-tetrode microdrive (weight 2.1 gr; Neuralynx), loaded with four tetrodes, where each tetrode was created by winding together four strands of insulated wire (17.8 μm diameter platinum-iridium wire) – as described previously ^7,8^. Tetrodes were gold-plated to reduce wire impedance to between 0.3–0.7 MΩ (at 1 kHz). The microdrive was then implanted 4.5 mm lateral to the midline and 0.3–0.7 mm anterior to the transverse sinus that runs between the posterior part of the cortex and the cerebellum. The microdrive was angled 15° anteriorally in the sagittal plane and 19° laterally in the coronal plane, to allow the tetrodes to reach MEC. Surgical procedures were described previously ^7^: We used an injectable anesthesia cocktail composed of Medetomidine 0.25 mg/kg, Midazolam 2.5 mg/kg and Fentanyl 0.025 mg/kg – and subsequently added additional injections as needed, based on monitoring the bat’s breathing and heart-rate. The craniotomy was sealed with an inert elastomer (Kwik-Sil or Kwik-Cast). A ground-screw was implanted in the skull’s frontal plate, and multiple bone-screws were attached to the skull using an adhesive (Super-Bond), and were subsequently covered by dental acrylic, to hold the microdrive stably in place. Following surgery, the tetrodes were lowered between 1.6–3.2 mm down on the day of the surgery. For each bat, one tetrode was left in an electrically-quiet zone and served as a reference, and the remaining three tetrodes served as recording probes. During recordings, each tetrode was lowered individually in small steps every day. A 16-channel wireless neural-recording device (‘neural-logger’; Deuteron Technologies, weighing 7.2 gr, including electronics, battery and protector) was attached to an Omnetics connector on the microdrive. Signals from all 16 channels of the 4 tetrodes were amplified (×200) and bandpass filtered (300 – 7,000 Hz), and were then sampled continuously at 29.3 kHz per channel, and stored on-board the neural-logger. During subsequent processing, the neural recording was further filtered between 600 – 6,000 Hz for spikes, and then 1-ms spike waveforms were extracted using a voltage threshold.

### Video tracking

The position of the bat was tracked via two cameras located at two of the upper corners of the flight-room. The cameras were connected to a video-tracker system (Neuralynx), which tracked the position of bright omnidirectional light-emitting diodes (LEDs), mounted on the bat’s head. The video data were sampled at a 25-Hz rate. The 3D position of the bat was then reconstructed using the direct linear transform algorithm applied on data from both cameras, which yielded a 12-mm spatial accuracy. The video data were synchronized with the neural recordings (neural logger) via a pseudo-random sequence of TTL pulses that was generated by the neural-logger system and was recorded on the Neuralynx system: this yielded a temporal synchronization better than 1 ms.

### Histology

Histology was done as described previously ^7^. At the end of recordings, we made electrolytic lesions (DC positive current of 30 μA, 15-s duration) to assist in the precise reconstruction of tetrode positions (e.g., Figure S6B). The bat was then given an overdose of sodium pentobarbital and, with tetrodes left *in situ*, was perfused transcardially using 4% paraformaldehyde. The brain was removed and thin sagittal sections were cut at 20- or 30-μm intervals. The sections were Nissl-stained with cresyl violet and were photographed to determine the locations of tetrode tracks in MEC. We subsequently used these digital photographs to assess the locations of recorded neurons within MEC (see Figure S6B; and see ref. ^7^ for details of the anatomical delineations). The layer of each recorded cell was assigned from the reconstructed tetrode position in these sections. The layer could be determined for 130 of the 170 recorded cells. Deep layer and superficial layer cells were recorded in different bats, hence layer comparison could not be separated from animal differences.

### Spike sorting and cell inclusion criteria

All spike-sorting procedures were identical to those described previously ^6–9,36–38^. Spike waveforms were sorted based on their relative energies and amplitudes on different channels of each tetrode (SpikeSort3D; Neuralynx). Data from all sessions – the behavioral session and the two sleep sessions – were spike-sorted together. Well-isolated clusters of spikes were manually selected, and a refractory period (< 2 ms) in the interspike-interval histogram was verified. We retained for further analysis only neurons that met the following inclusion criteria: (i) were stably isolated throughout all the sessions, including the pre and post sleep sessions; (ii) emitted ≥ 40 spikes in-flight; (iii) were recorded in a behavioral session that lasted at least 45 min (median duration was 66 min); (iv) the bat spent at least 150-s in flight (median time in-flight was 545 s). A total of 170 well-isolated, stable cells, which met all these criteria, were recorded in the MEC (as was confirmed by histology).

### Computing firing-rate maps

Firing-rate maps were constructed using flight epochs. A flight epoch was defined as a continuous epoch with flight-speed > 120 cm/s. To avoid stationary-data on the platforms from contaminating our flight-data, we omitted a buffer of ∼1-s at the beginning and end of each flight. We grouped the X-Y positions of the behavioral video frames into 15 × 15 cm bins, and calculated the two-dimensional behavioral occupancy map (time-spent map; we required a minimal time-spent of 0.25-s per bin, in order to include this bin; for maps of partial data [e.g., maps of significant platform] we required a shorter minimal time-spent of 0.08-s). We did the same for the X-Y positions of spike locations, to produce a spike-count map. We then smoothed both the spike-count map and time-spent map with a Gaussian kernel (σ = 2.5 bins), and then we divided the two-dimensional spike-count map by the two-dimensional time-spent map, to obtain a two-dimensional firing-rate map (Figure 1, Figure 3, Figure S2).

### Stability analysis

For each cell, we separated the data into the first and second halves of the session (bisection of the session time), and constructed separate firing-rate maps for each half (example: Fig. 1B(iii)). We then correlated the two maps using Pearson’s correlation coefficient *r*, and plotted the histogram of correlation coefficients for all the significant cells (*n*=44 cells; Figure 2F).

### Localization of firing

To assess the localization of firing of the action-specific cells (position × action cells) near the platforms, we computed the firing of cells as a function of distance along the flight trajectory from a significant platform position (Figure 2E; see below for definition of significant platforms). Specifically, we calculated for each cell and each significant platform the firing-rate based on all the flights, at a flight distance of up to 5 meters from the platform, binned at distance-bins of 0.25 m. For each platform, we included only distance-bins that had ≥ 10 flights for that cell. Each flight was normalized to its mean firing-rate. We then calculated, for each cell separately, the mean firing-rate versus distance of all the flights to all the significant platforms for that cell (separately for landing and takeoff actions), and then normalized the resultant curve of firing-rate-versus-distance by its mean across distances (Figure 2E, gray lines: each line is one cell). We subsequently calculated the population mean firing-rate for all the significant cells in the current action, namely, separately for takeoff and landing, including only distance bins with data from ≥ 10 cells (Figure 2E, thick black lines). To control for localization of firing near platforms in general (rather than near significant platforms, as might be the case e.g. in border cells or in putative ‘platform cells’), we performed the same calculation on all the platforms in all the non-significant cells (Figure S4). We repeated the same analysis as a function of time before landing and after takeoff (Figure 2E, bottom).

### Selectivity of single cells

For each significant cell, we computed the fraction of tested platform × action combinations that were significant (Figure 2D). We use “sparse” here referring to a single cell (rather than in the population sense of sparse coding), meaning that each cell coded for a small fraction of the combinations available to it.

### Position × action analysis: Per-platform inclusion criteria

In this analysis, we characterized neuronal responses within circumscribed areas in the vicinity of each platform under different actions. The vicinity of a platform was defined as the volume within a sphere of 1 meter radius centered on the platform (‘vicinity-sphere’). This radius was chosen a priori from behavior, as bats decreased and increased their flight speed within approximately 1-m of a platform during both landing and takeoff (Figure S3). Because the radius was set prior to the neural analysis, the post-hoc observation that firing rates decreased beyond 1m (Figures 1B-C, 2E) is consistent with, but not a consequence of this definition. For landing and takeoff, we analyzed only the last 1s flight before landing and the first 1 s flight after takeoff. This cutoff was chosen to exclude any re-entries to the vicinity-sphere that are not part of the landing and takeoff itself. A bat could pass in the vicinity-sphere earlier in a flight that ended in landing there, and could re-enter later in a flight that took-off from there. One second covered the action itself, because at takeoff and landing speeds (Figure 3E) the bat crossed the 1m vicinity sphere in less than 1s. For each platform, we divided the flights that passed through its vicinity-sphere to three actions: takeoff (when the flight started from that platform); landing (when the flight ended at that platform); and pass-by (when the flight went through the vicinity-sphere mid-flight). Under each action, we analyzed only the platforms that met ‘valid platforms’ criteria – as follows: (1) the platform was in the line-of-sight of both cameras (such that landing and takeoff actions were recorded); (2) the platform had ≥ 5 valid flights inside its vicinity-sphere. Valid flights within the vicinity sphere were defined as follows: (i) The flight-segment was within the spatial vicinity of the platform: within a radius of < 1-m. (ii) Temporally close to the action: for takeoff and landing – we included only flight-segments within 1 second from the beginning or end of that flight, corresponding to takeoff or landing on that platform; for pass-by – we included only flight-segments that were *not* part of any landing/takeoff action on *any* platform: we therefore included for pass-by analysis only flight-segments that occurred > 0.5 second from takeoff or landing on any platform. (iii) A long enough flight: duration > 0.2 seconds inside the vicinity-sphere. (iv) Flight without U-turns: with straightness index > 0.25 (where the straightness index was defined as the length of the straight line connecting the start and end of the trajectory [the trajectory segment within the vicinity-sphere], divided by the trajectory length). This criterion excluded 440 of 13,618 flights through vicinity-spheres (3.2%). At the significant platform × action combinations, 2.6% of flights were excluded. U-turns were excluded because, when a bat approached a platform and turned away, we could not distinguish an aborted landing (a change of plan) and a flight that was never intended to land. To test for significance of increased firing in each vicinity-sphere for each action, we considered only action-platform combinations (a vicinity-sphere under a specific action) that showed reliable spiking activity: either ≥ 5 flights with spikes in the vicinity-sphere in that action, or > 20% of flights in the vicinity-sphere which exhibited spiking in that action. To be considered for a significance test, a platform × action combination had to pass both the validity-test and the spiking reliability test described above.

To test for significantly-increased firing, we then compared the number of spikes emitted inside the vicinity sphere for each directed action-flight to the number of spikes expected to be emitted in the same flight trajectory without directed-action – where the expected number was determined by assuming Poisson firing (paired one-sided *t*-test on the actual number of spikes in all the valid flights compared to the expected number of spikes ^17^; we did a one-sided test because many of the neurons had very low background firing, and we looked only for elevations in firing-rates). Specifically, to obtain the expected number of spikes, we first calculated the mean firing-rate inside the vicinity-sphere for the pass-by flights. Second, we calculated the mean of the Poisson distribution of the expected spike-counts, by multiplying this mean firing-rate by the flight-duration inside the vicinity-sphere ^17^. This *t*-test was Bonferroni-corrected for the number of valid platforms × actions (i.e., if 7 platforms were valid in both landing and takeoff, we Bonferroni-corrected by 14 = 7 platforms × 2 actions [takeoff/landing]). Following Fenton and Muller ^17^, we used the pass-by flights through the same vicinity-sphere as the baseline, rather than a shuffle of spike times, because this compares the action flights with flights through the same location, and thus tests for action-specific firing at that position rather than for spatial tuning in general. A shuffle of spike times tests the significance of the whole firing rate map, whereas this approach tests each platform × action combination separately. A combination was considered significant if *p* < 0.05 after Bonferroni correction.

### Control for head-direction

We tested each alternative variable separately because he limited sampling of directed flights in each of the platforms did not allow a joint model of all variables, such as a generalized linear model (GLM). First, we asked whether pure head-direction cells could be mistaken for position × action cells. This is a concern because the position of the platforms near the walls often constrained the bats to specific head directions. Indeed, when we calculated the head-direction tuning curve using all the flights to the preferred platform × action, it was often aligned with the head-direction tuning of the entire cell (Figure 3A-B, middle column: red curve – all data from the cell; yellow curve – data from the significant platform-action combination; blue curve – the bat’s head-direction during the significant platform-action combination, computed from time spent). To test this possibility, we calculated for the entire cell the width of the head-direction tuning curve at half-height. We then colored all the behavioral positions in which the bat was within this head-direction tuning-width (Figure 3A-B, right column, black dots). If these were pure head-direction cells, we would expect the black dots (simulated head-direction activity) and the red dots (real spikes) to be highly spatially-overlapping; however, we found that the real firing was much more localized (Figure 3A-B, right column: compare red dots to black dots). To test whether the head-direction tuning during the action reflected the bat’s behavior, for each significant platform-action combination we computed inside the vicinity-sphere two head-direction histograms: one of the bat’s behavior (time spent) and one of the spikes (spike counts). We fitted each histogram with a von Mises function, and computed its full width at half height. We then compared the widths of the spike and behavior histograms across combinations (Figure 3C; Pearson correlation; because both widths are noisy measurements, the regression line was fitted with total least squares rather than ordinary least squares; n=64 combinations in 44 cells).

Second, we asked whether our results could be explained by position × head-direction cells (rather than position × action cells). For each cell with a significant position × action activity, we computed the head-direction tuning curve confined to that cell’s ‘vicinity sphere’ near the relevant platform under the significant action (i.e., we computed the head-direction tuning curve of the flights in the significant position-action combination). We next extracted this tuning curve’s width at half height, yielding the angular (directional) range for firing in-action. We then calculated the firing-rate of the cell at the relevant vicinity sphere under the significant action – considering only behavior and firing that took place within the relevant angular range (‘in-action angular-range’), as explained above –– and we compared it to the firing-rate of the same cell at the *same* position under pass-by flights – whenever those pass-by flights occurred within the *same* angular-range (Figure 3D). We included only combinations with at least 1 s of data within this angular range in both the action and the pass-by flights (n=29 combinations in 22 cells). Thus, we controlled in this analysis for both position and head-direction. If these cells were coding for position × head-direction, the firing rates at the same position and head-direction should have been comparable between the preferred action and the pass-by flights. Instead, we observed that action flights elicited a large increase in firing-rate as compared to pass-by flights (Figure 3D; median increase 66%, where percent change = (action – pass-by) / ((action + pass-by)/2) × 100; Wilcoxon signed-rank test compared the differences between action and pass-by firing rates to zero: *p* = 7.9×10^−5^) – indicating that head-direction and position *per se* cannot account for the observed selectivity.

### Control for speed

To investigate whether the position × action firing fields that we found could be explained by a speed signal, we conducted two analyses. First, we compared the bat’s speed in the preferred position × action of the neuron, versus the speed for all the other positions for the *same* action (Figure 3E, top) –– for example, for a cell responsive to landing, we compared the speed when the bat was landing on the cell’s preferred platform as compared to when it was landing on the non-preferred platforms (and likewise for takeoff). Second, we compared the bat’s speed in the preferred position × action of the neuron, versus the speed for the other action for the *same* position (Figure 3E, bottom). For each cell, we calculated for all the flights the mean speed of the 5 outermost video-frames as the bat entered/exited the 1-m vicinity-sphere around the platform (entering/exiting corresponds to landing/takeoff). We then computed a percentage speed contrast index (*a* – *b*)/(*a* + *b*) × 100 (*a* is speed for the preferred combination, *b* is the compared speed). We generated the histogram of these for the population of cells (Figure 3E, right; *n* = 49 different actions in 44 cells: 28 cells which responded to landing, and 21 cells which responded to takeoff, with 5 cells responding to both, and tested against zero with a one-sample t-test).

### Statistics

For the test of increased firing at each platform × action combination we used a one-sided paired *t*-test, with a probability threshold of 0.05. All other comparisons were two-sided: Wilcoxon signed-rank test (Figure 2F, 3D and 4G) or one-sample t-test (Figure 3E). Bonferroni corrections for multiple comparisons were applied where relevant (see above). Correlations were based on Pearson’s correlation coefficient *r*, except two cases where we used the Spearman correlation coefficient *ρ* due to non-Gaussian distribution of the data (Figure 2C and Figure 4G). Differences between fractions of cells coding for landing and takeoff were assessed with McNemar’s test for paired proportions with continuity correction, because the same cells contributed to both categories. The prevalence of position × action cells in deep and superficial layers was compared with a χ^2^ test.

### Model: low-dimensional decomposition of hippocampal activity under random and directed movement

Recent studies ^14,16^ have modeled the MEC-hippocampal loop as *P* ≈ *GW,* where the matrix *P* is the activity of a population of hippocampal place cells across spatial positions (rows, positions; columns, cells); *G* is the activity of MEC grid cells across positions; and *W* are the synaptic weights between them, expressing a bidirectional relationship between the MEC and the hippocampus. *G* is obtained as a low-dimensional decomposition of P (ref. ^16^), that is, the set of components that best reconstruct P such that multiplying *G* by *W* aligns with hippocampal activity *P*. Without constraints, these components are the eigenvectors (principal components) of the spatial covariance of hippocampal activity, Σ*_P_=PP*^T^. When these components are constrained to be non-negative, they exhibit hexagonal spatial pattern, reminiscent of grid cells, suggesting the grid pattern exhibits a low-dimensional representation of the hippocampal population place map ^16^ (Figure 4A-B). These studies derived *P* from homogeneous random-walk movement, such that its spatial structure was the same across space and the correlation matrix Σ*_P_=PP*^T^ is homogeneous across space ^14,16,39^. Here, we extended this framework to include directed movement towards and away from the platforms, in which the spatial structure of behavior is non-homogeneous (Figure 4C), and asked which low-dimensional components emerge alongside grid cells. Following the predictive-map view of the hippocampus ^15^, the population activity P describes the location the animal is likely to be shortly afterwards. The model had three steps: 1) a transition matrix T described movement; 2) P was described as the predictive future position from each location, as attributed to hippocampal population activity; 3) P was decomposed into grid components and other, free components.

#### Building the directed transition matrix T (to be used for P)

The environment was discretized into 64 × 64 bins. Random movement was described by a diffusion rate matrix T_RW_, in which the rate of moving from one bin to another depended only on the distance between them, following a difference-of-Gaussians profile (narrow Gaussian of σ ≈ 0.45 m, minus a wider Gaussian that is of σ ≈ 0.55 m). Each row was normalized to sum to zero. We simulated directed behavior (takeoff and landing towards a platform) by adding to T_RW_ a directed spatially non-homogenous drift T_drift_, derived from a Gaussian potential well centered on the platform (σ = 0.5 m), pointing towards the platform for landing and away from it for takeoff (T_P×A_= T_RW_ + T_drift_; Figure 4C). T_drift_ peaked about 0.5 m from the platform and was negligible beyond 2 m, so T_P×A_ differed from T_RW_ only near the platform. This was done separately for each combination of platform and action (6 platforms × 2 actions).

#### Creating a non-homogeneous matrix P

We modeled hippocampal activity as the propagator matrix of the movement dynamics, exp(τT), whose entry (i,j) is the probability of being at bin j a time τ after being at bin i in transition matrix T. The propagator thus describes where the animal is likely to be in the near future, consistent with the view of place cells as a predictive map ^15^. For random movement P_RW_ = exp(τ_RW_T_RW_). For each platform and action P _P×A_ = 0.5exp(τ _P×A_ T_P×A_) + 0.5exp(τ_RW_T_RW_), combining directed and random movement.

#### Low-dimensional decomposition

We computed the low-dimensional decomposition of the non-homogeneous matrix *P*, imposing half of the components of the low-dimensional decomposition to be grid cells *G* (48 components in total: 24 grid and 24 free). That is, for random movement PRW= GW, and for each platform and action *P* _P×A_ ≈ *GW*_G_ + *A*_P×A_ *W*_A_. Here, G are the same grid components in all cases; *A*_P×A_ are the two free components fitted for that platform and action; together, the *A*_P×A_ of all platforms and actions form the population of position × action components; and *W*_G_ and *W*_A_ are the corresponding weights. The other half of the components remained unconstrained. First, the grid components were created by optimizing the random walk propagator P_RW_. Second, for each distinct *P* (i.e. for each platform-action combination), we optimized two free low-dimensional decomposition components, while keeping the same grid cell components fixed across all combinations (6 platforms × 2 actions × 2 components = 24 components). The free components were initialized randomly with small Gaussian variance; the result did not depend on the starting point (tested with different random seeds). The unconstrained components exhibited localized activity near the locations of inhomogeneity (i.e., near the platforms) – reminiscent of our experimentally-recorded neurons. This localization was not imposed by the model.

#### Compositional representation of space under flexible behavioral dynamics

The decomposition process as described above yields sub-populations of spatially-localized, action-specific low-dimensional components (*A_Takeoff_, A_Landing_*) for each platform: these components are similar to the position × action cells that we found in MEC; while the other half of the components were constrained to reflect random-walk behavior – resulting in grid cells (*G;* Figure S7). Crucially, the grid cell population is always active, while the position × action cells switch on or off based on the bat’s behavior – enabling a flexible, compositional code. For example, consider a flight that starts with a takeoff from platform 3, transitions into random-walk flight, and finally ends with a landing on platform 7 (Figure S7B). The behavioral dynamics change throughout this flight, and the hippocampal population activity changes accordingly. To accommodate this, along the flight, first *A_Takeoff-Platform3_* co-activates with *G,* then only G remains active during random-walk flight, and finally G is co-active with *A_Landing-Platform7_* – and their activity is linearly composed. By allowing localized position × action firing-fields to be superimposed on the spatially global grid population, this framework avoids the need to embed platform biases directly into the grid cells. As a result, the system can flexibly adapt to different multi-step trajectories without requiring a separate grid-based code for each new platform-related behavior.

#### Fractional residual variance

We ranked the firing maps of the cells (components) by the fractional residual variance (FRV) with respect to the spatial population covariance Σ_P_ = *PP^T^* (ref. ^40^), i.e., by how much the activity of each MEC neuron contributes to the hippocampal activity:

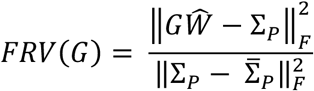

where 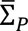 is the mean over the population covariance per position, and 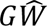 is the least-squares estimate for Σ*_P_.* Each component was ranked by the value of the FRV when this component was omitted (leave-one-out) – indicating its importance in explaining *P*. The FRV was calculated in two ways: (1) under directed non-homogeneous *P* (Figure 4D, top matrix). The FRV score for the ‘grid cells’ under non-homogeneous *P* was computed as the average score across all directed non-homogeneous matrices. (2) under random-walk homogeneous *P* (Figure 4D, bottom matrix). In Figure 4D, components were first ordered by the group (grid or position × action), by how much the group’s removal increased FRV. Within each group, components were ordered by their leave-one-out FRV value.

#### Comparison of model and data

We compared the firing rate map of each of the 44 position × action cells with the maps of the 48 model components (24 grid and 24 position × action components). Each cell’s map was resized to the 64 × 64 resolution of the model component maps. Component maps were smoothed with a two-dimensional Gaussian kernel (σ = 3.2 bins, 5% of the map width). Because the model environment was not aligned exactly to the room, we allowed small translations of the model map relative to the recorded map (up to ±6 bins in steps of 2 bins along each axis, about 10% of the map size). For every combination of recorded cell, model component, and translation, we computed the Spearman correlation between the two maps. For each cell, we then kept the highest correlation across translations and components, separately for the grid and the directed action components. As a control, we repeated the analysis with spatially shuffled model components, generated by randomly shuffling the pixels of each component map (100 independent shuffles). Best-fit correlations with the two classes of components were compared across cells with a two-sided Wilcoxon signed-rank test (*p* = 6.4 × 10^-4^, Figure 4G), and each cell was assigned to the class with the higher best-fit correlation (Figure 4H).

## Data and code availability

All the behavioral and neural data in this study were analyzed using custom code written in Matlab; the modeling work was carried out in Python. The data and code that support the conclusions of this study are freely accessible online at Zenodo.

