## Supplementary figures and images for "Position × action coding in the medial entorhinal cortex of flying bats"

### Supplemental Figures

#### Figure S1

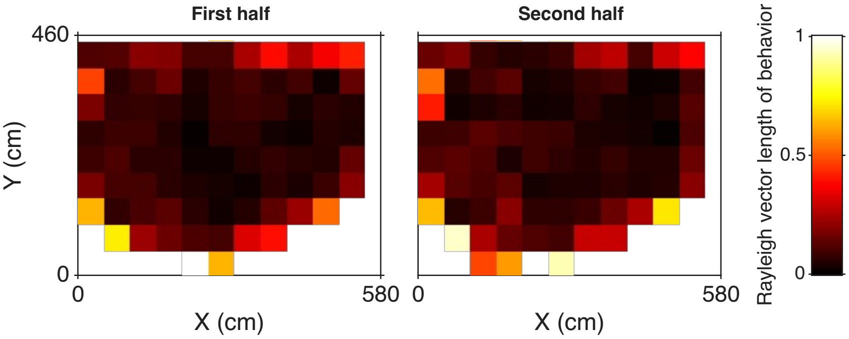

First half
Second half
Y (cm)
460
0
0
580
X (cm)
0
580
X (cm)
Rayleigh vector length of behavior
1
0.5
0

#### Figure S2

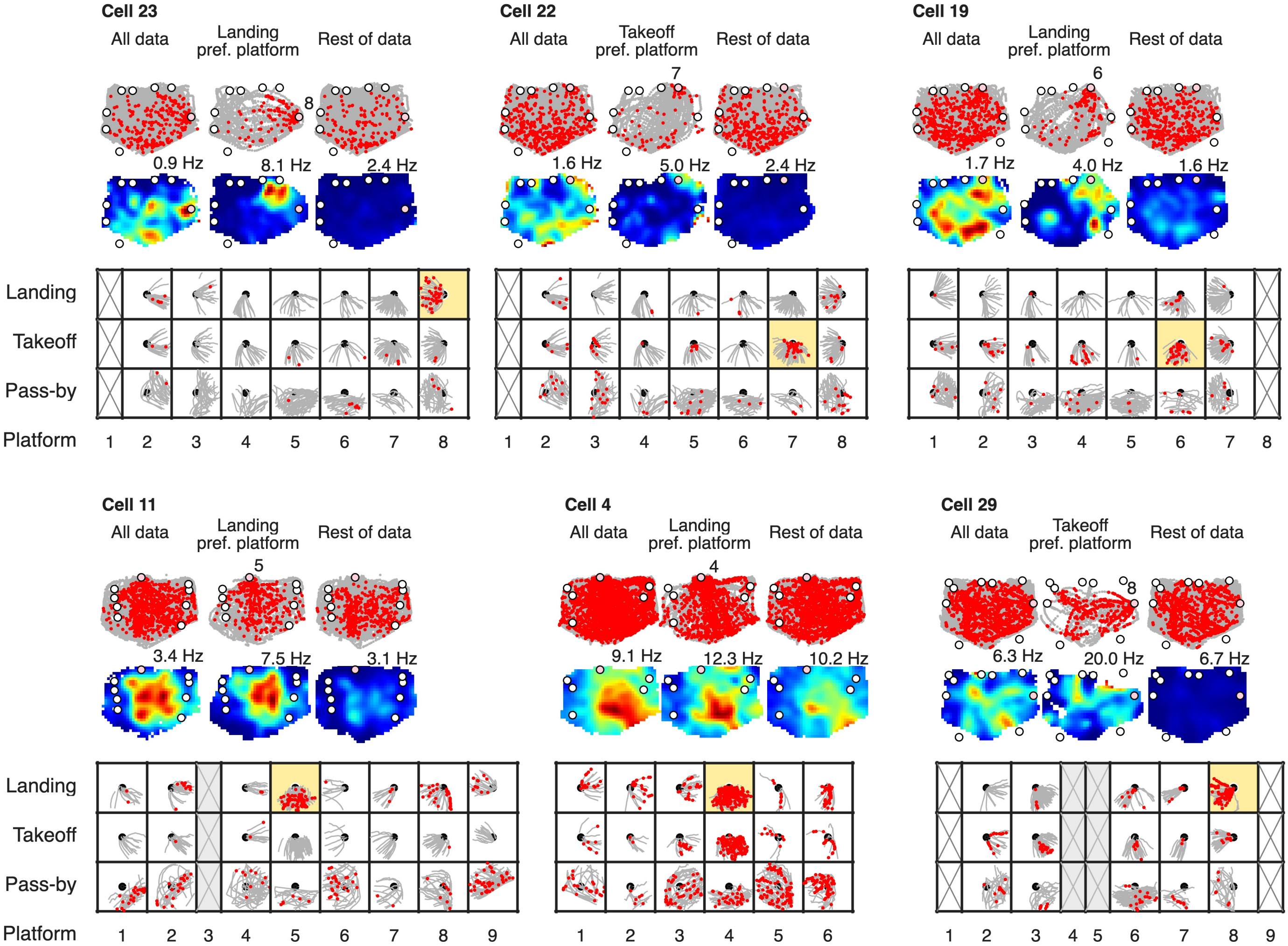

Cell 23
All data
Landing pref. platform
Rest of data
8
0.9 Hz
8.1 Hz
2.4 Hz
Landing
Takeoff
Pass-by
Platform
1 2 3 4 5 6 7 8
Cell 22
All data
Takeoff pref. platform
Rest of data
7
1.6 Hz
5.0 Hz
2.4 Hz
1 2 3 4 5 6 7 8
Cell 19
All data
Landing pref. platform
Rest of data
6
1.7 Hz
4.0 Hz
1.6 Hz
1 2 3 4 5 6 7 8
Cell 11
All data
Landing pref. platform
Rest of data
5
3.4 Hz
7.5 Hz
3.1 Hz
Landing
Takeoff
Pass-by
Platform
1 2 3 4 5 6 7 8 9
Cell 4
All data
Landing pref. platform
Rest of data
4
9.1 Hz
12.3 Hz
10.2 Hz
1 2 3 4 5 6
Cell 29
All data
Takeoff pref. platform
Rest of data
8
6.3 Hz
20.0 Hz
6.7 Hz
1 2 3 4 5 6 7 8 9

Figure S3

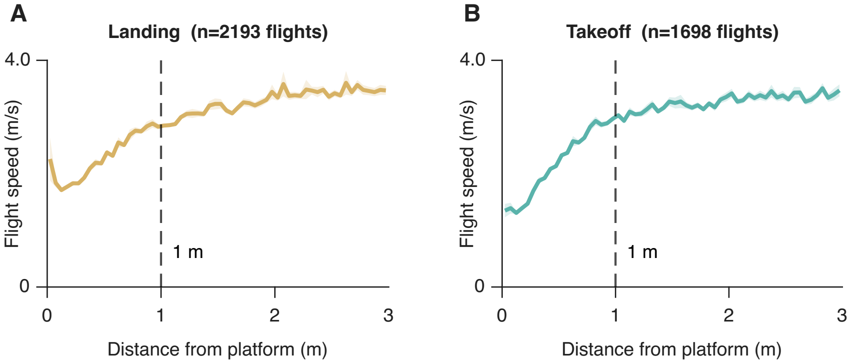

A
Landing (n=2193 flights)
Flight speed (m/s)
4.0
0
1 m
0 1 2 3
Distance from platform (m)
B
Takeoff (n=1698 flights)
Flight speed (m/s)
4.0
0
1 m
0 1 2 3
Distance from platform (m)

#### Figure S4

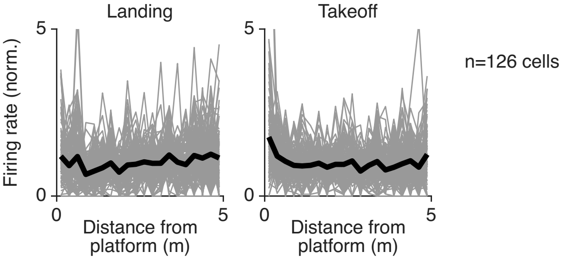

Landing
Firing rate (norm.)
5
0
0
5
Distance from platform (m)
Takeoff
5
0
0
5
Distance from platform (m)
n=126 cells

#### Figure S5

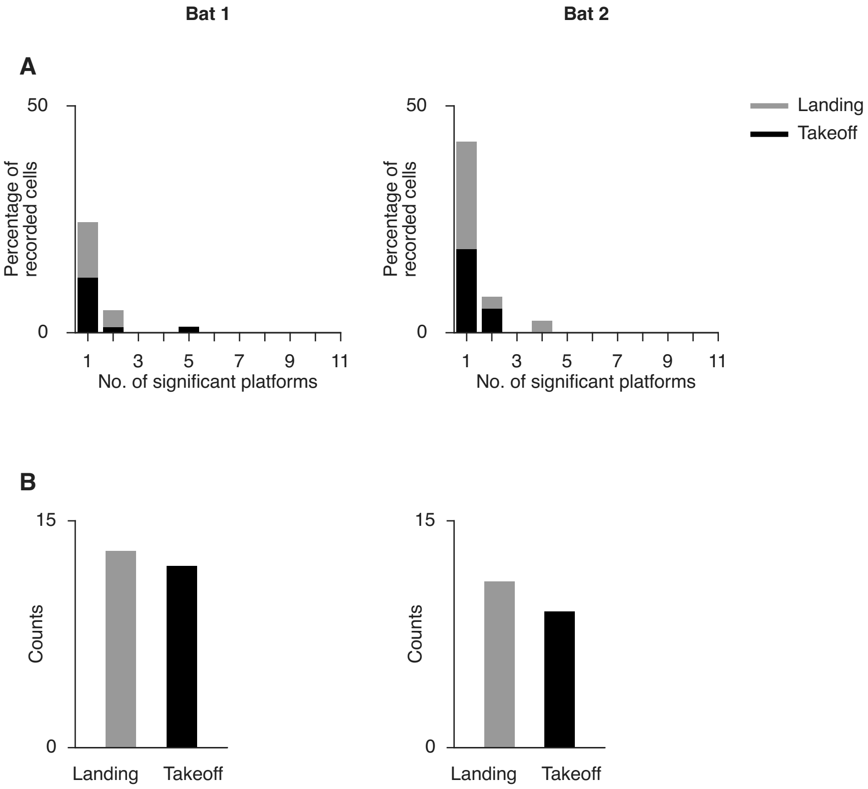

Bat 1
Bat 2
A
50
0
Percentage of recorded cells
1 3 5 7 9 11
No. of significant platforms
50
0
Percentage of recorded cells
1 3 5 7 9 11
No. of significant platforms
Landing
Takeoff
B
15
0
Counts
Landing
Takeoff
15
0
Counts
Landing
Takeoff

#### Figure S6

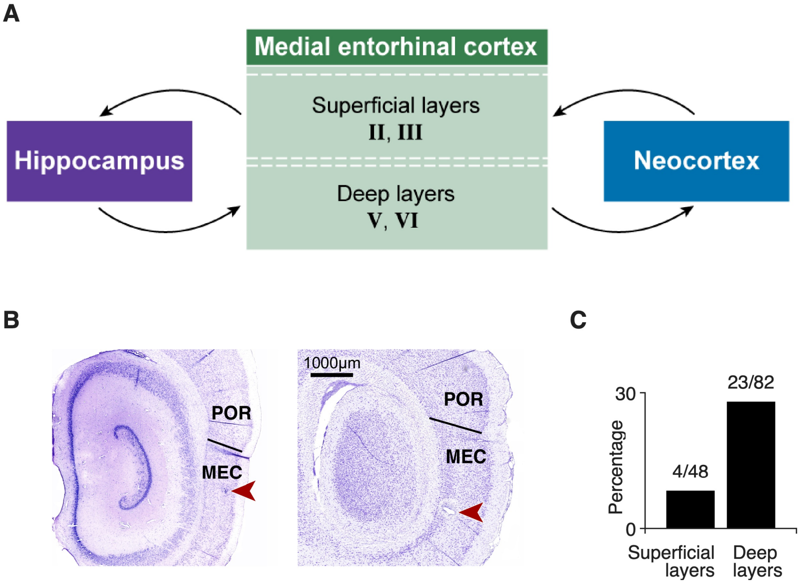


A
Medial entorhinal cortex
Superficial layers
II, III
Deep layers
V, VI
Hippocampus
Neocortex
B
POR
MEC
1000µm
POR
MEC
C
Percentage
30
0
4/48
23/82
Superficial layers
Deep layers

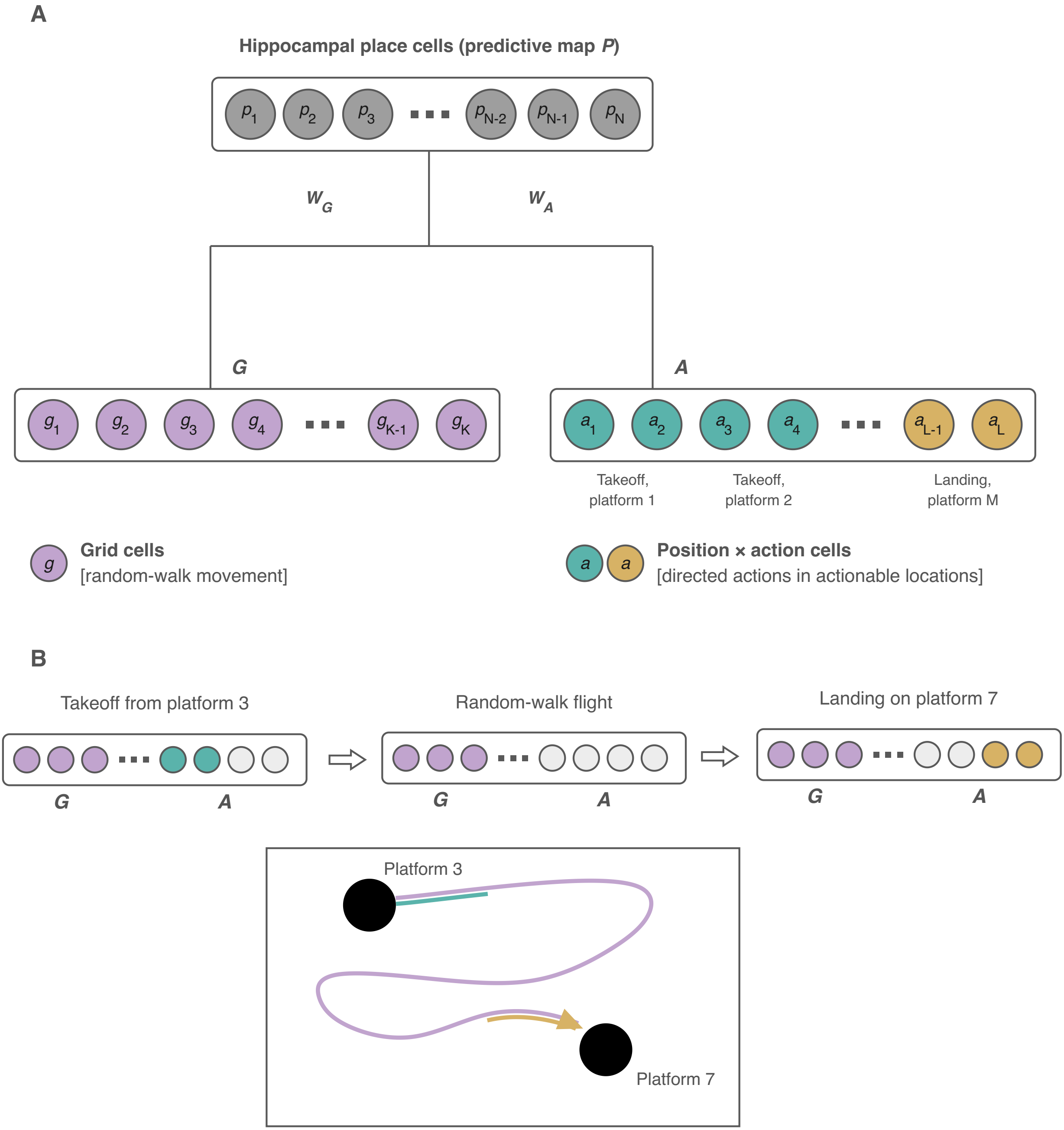


**Example**: Takeoff from platform 3, random-walk flight, and landing on platform 7
